# SAmPull: Single-Molecule Amplified Pulldown for High-Throughput Detection of Neurodegenerative Disease Associated Protein Aggregates

**DOI:** 10.64898/2026.12.09.772179

**Authors:** Ryan Ferguson, Daniel C. Edwards, Krzysztof M. Bąk, Ji-Eun Lee, Noelia Pelegrina-Hidalgo, Tianxiao Zhao, Ross Wallace, Justyna Cholewa-Waclaw, James Evans, Kristin Piché, Ariel Louwrier, Rachel Angers, Patrick Downey, Sonia Gandhi, Annamaria Lilienkampf, Rebecca Saleeb, Mathew H. Horrocks

## Abstract

Single-molecule pulldown assays combine conventional immobilization approaches with single-molecule fluorescence microscopy to directly visualize individual protein complexes. Despite their widespread use, the potential of these assays is limited by low throughput and the requirement of specialist microscopes, which limit scaling and adoption in clinical and industrial settings. Here, we present a two-pronged strategy to adapt single-molecule assays for standard fluorescence microscopes, while substantially increasing their throughput. First, we present a streamlined surface functionalization protocol that enables implementation in multi-well plates. Second, we use fluorescence DNA amplification to boost signal intensity, allowing single-molecule detection on less sensitive instruments. We validate the utility of this approach by detecting both recombinant and endogenous neurodegenerative disease-associated aggregates. We achieve a limit of detection of 42 fM for alpha-synuclein oligomers and report the ability to detect over 500,000 individual protein aggregates in just two minutes of imaging time, marking a substantial improvement in the throughput of single-molecule assays. Overall, this modified workflow enables single-molecule assays to be performed in non-specialist laboratories on tens of thousands of samples, transforming the technique into a high-throughput, plate-based single-molecule assay and opening avenues for its use in large-scale diagnostics.

**ToC Graphic:** 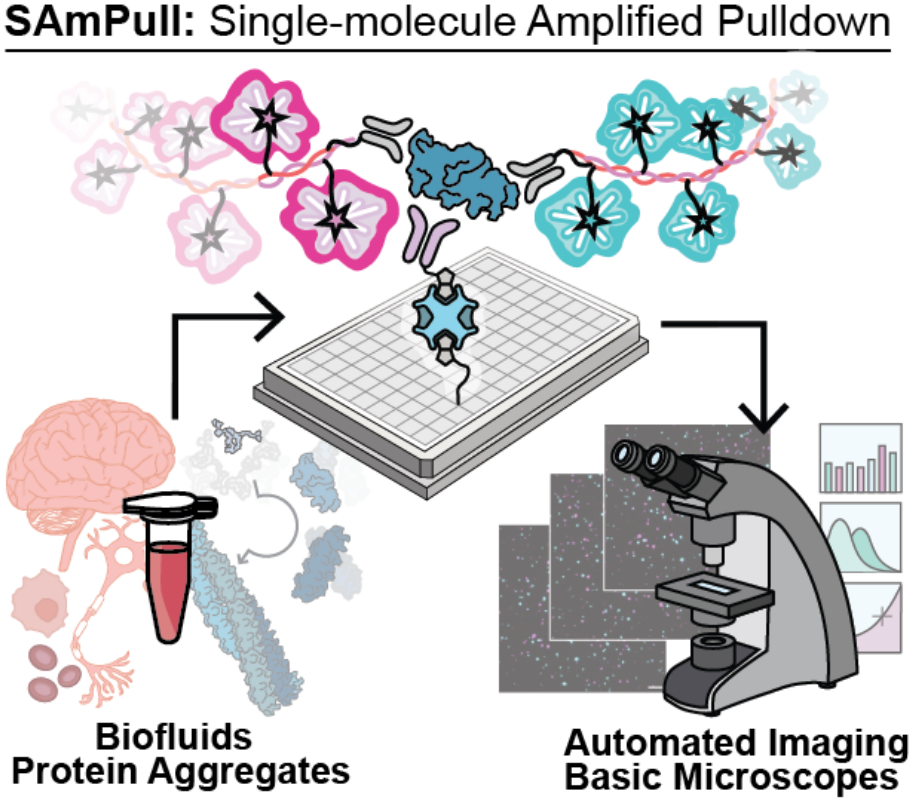

## Introduction

Protein-protein interactions underpin the formation of multiprotein complexes that are essential to virtually every cellular pathway. Aberrant interactions between proteins can also drive the irreversible formation of aggregates, which are central to the pathology of several neurodegenerative disorders, including Parkinson’s disease (PD), Alzheimer’s disease (AD) and Amyotrophic Lateral Sclerosis (ALS) [1]. Our ability to interrogate such assemblies is therefore fundamental for advancing our understanding of both normal cellular function and disease mechanisms.

The heterogeneity and low abundance of many protein complexes can make their detection challenging using conventional ensemble biochemical approaches. Single-molecule pulldown assays were developed to overcome these limitations by combining the molecular specificity of immunoprecipitation with the sensitivity of single-molecule fluorescence microscopy [1]. In these assays, antibodies are used to immobilize target molecules on a passivated glass surface, and individual complexes are subsequently visualized using total internal reflection fluorescence (TIRF) microscopy. This approach has enabled single-molecule imaging to interrogate protein complex formation, composition, stoichiometry, and binding kinetics [1–5]. Its potential for rare biomarker detection has been demonstrated in neurodegenerative disease, where biofluid-derived protein oligomers are distinguished from healthy monomer based on intensity, conformation-specific labeling, or increased epitope availability using Single-molecule Two-color Aggregate Pulldown (STAPull) (***Figure 1a***) [6, 7].

**Figure 1.**
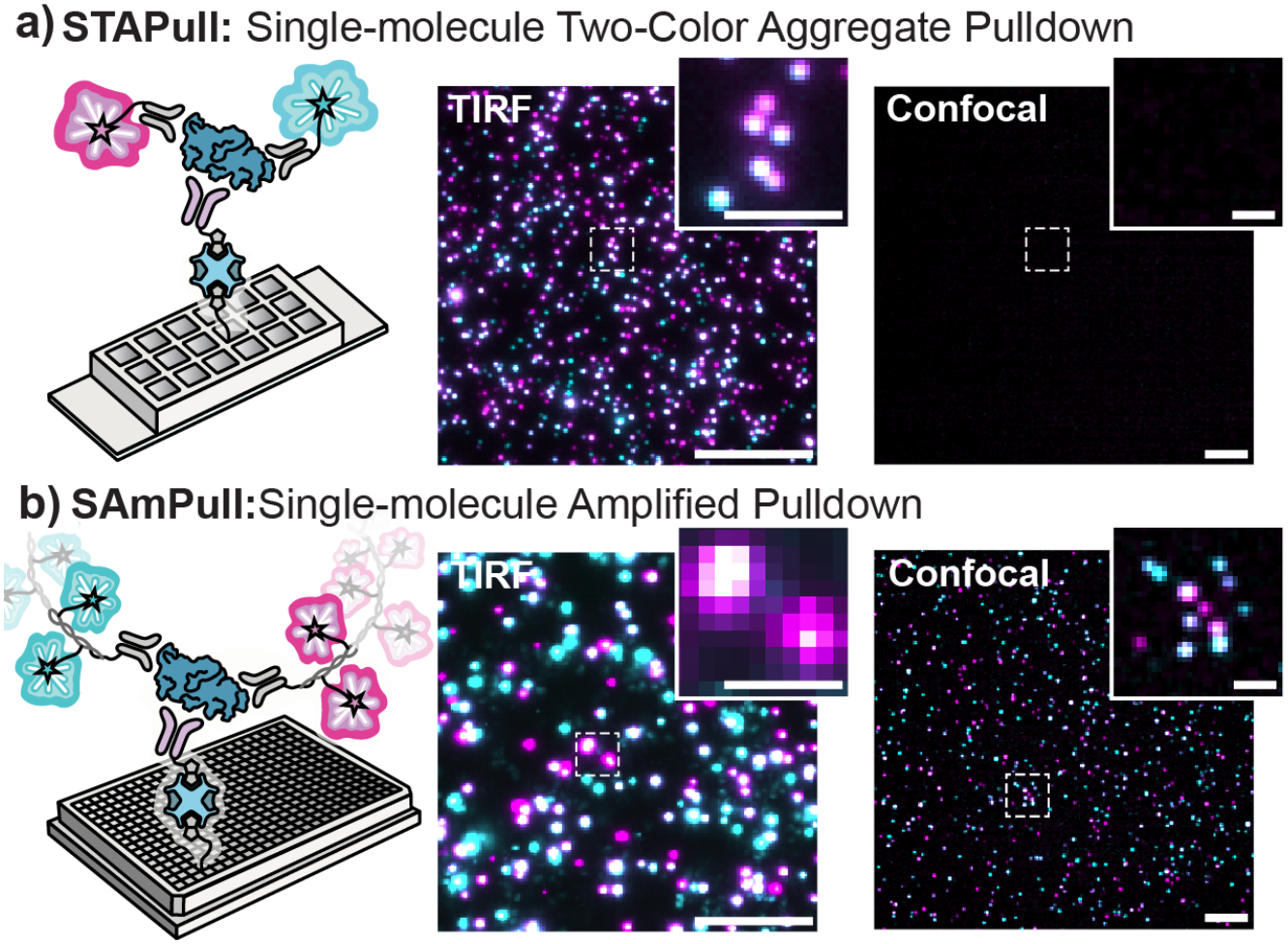
Comparison of SAmPull with STAPull. a) STAPull uses fluorophore-labeled antibodies to detect protein aggregates immobilized on a glass coverslip. Two-color puncta corresponding to aSyn oligomers are detectable using TIRF microscopy, whereas spinning-disk confocal microscopy precludes single-molecule detection. TIRF image scale bars: 10 µm, insets: 2.5 µm. Confocal image scale bars: 20 µm, insets: 4 µm. b) SAmPull produces amplified fluorescent signals via DNA hybridization and can be prepared within multi-well plates. Localized signal amplification permits two-colour detection of aSyn oligomers by both TIRF and confocal microscopy.

Despite their potential for mechanistic studies and biomarker discovery, pulldown assays remain inherently low-throughput due to laborious surface preparation and the requirement for bespoke TIRF microscopes. These constraints limit their wider adoption in industry and in non-specialist academic laboratories. To make single-molecule assays a routine tool, they must be adapted for higher throughput and for use on more accessible imaging platforms. Achieving this requires both simplified protocols for plate-compatible surface passivation and enhanced signal for detection on less sensitive instrumentation.

Here, we present Single-molecule Amplified Pulldown (SAmPull), a single-molecule assay compatible with standard confocal and widefield microscopes. SAmPull employs sequential hybridization of fluorescently labeled DNA hairpins to produce tunable, amplified signal that can be easily multiplexed using orthogonal DNA modules. By combining this with a streamlined surface passivation protocol, SAmPull enables detection of individual molecules in multiwell plates under low signal-to-background conditions.

We demonstrate the utility of SAmPull by imaging PD- and ALS-associated aggregates, alpha synuclein (aSyn) and TDP-43, using the two-color strategy previously reported by our lab (***Figure 1b***)[6]. By permitting specific detection of individual complexes on widely available microscopes, SAmPull has the potential to democratise the use of single-molecule assays and accelerate both basic discovery and translational research in neurodegeneration and beyond.

## Results and Discussion

### Adaptation of single-molecule pulldown for high-throughput imaging on standard microscopes

Unmodified glass surfaces promote extensive non-specific adsorption of biomolecules, obscuring individual complexes and compromising assay specificity. To overcome this, a range of coating strategies have been developed that suppress non-specific binding while permitting specific immobilization via immunocapture [8–10]. The most widely used approach relies on covalent APTMS-PEG functionalization with biotin doping, which provides highly selective pulldown, but is complex and costly. Furthermore, the use of harsh chemicals such as glacial acetic acid, which can degrade plastics and adhesives and release fluorescent impurities, prevents compatibility with multiwell plates.

As a simpler surface-passivation alternative, we used a PLL-PEG graft copolymer, which coats the surface with PEG through the electrostatic interaction between glass and PLL [11]. This one-step process negates the requirement for harsh chemical treatment and can be readily scaled for use in a multi-well plate. Successful surface passivation strategies for single-molecule experiments limit background detections from autofluorescence and non-specific binding while enabling specific capture of target proteins. Therefore, we first established that PLL-PEG generates negligible autofluorescence in both 488- and 647-excited channels (342 ± 2 and 238 ± 1 mean photon intensity baseline) compared to non-treated surfaces (335 ± 1 and 237 ± 0 mean photon intensity baseline, respectively) (***SI Figure 1***). We then verified the surface limits non-specific binding through the addition of fluorescently-labeled antibodies (***SI Figure 2***), which demonstrated up to 34-fold lower non-specific detection with PLL-PEG coating compared with untreated glass. 20% of the PEG chains in the copolymer used were biotinylated, enabling immobilization of biotinylated antibodies via a streptavidin bridge (***Figure 2a***). A potential limitation of the PLL-PEG approach is that adsorption relies on electrostatic interactions, unlike the covalent attachment achieved with APTMS, and therefore PLL-PEG-coated plates may not be suitable for long-term storage prior to use. The simplicity and speed of the procedure, however, make on-demand preparation straightforward, providing a practical and accessible route to low-autofluorescence, low-background surfaces for single-molecule pulldown assays.

**Figure 2.**
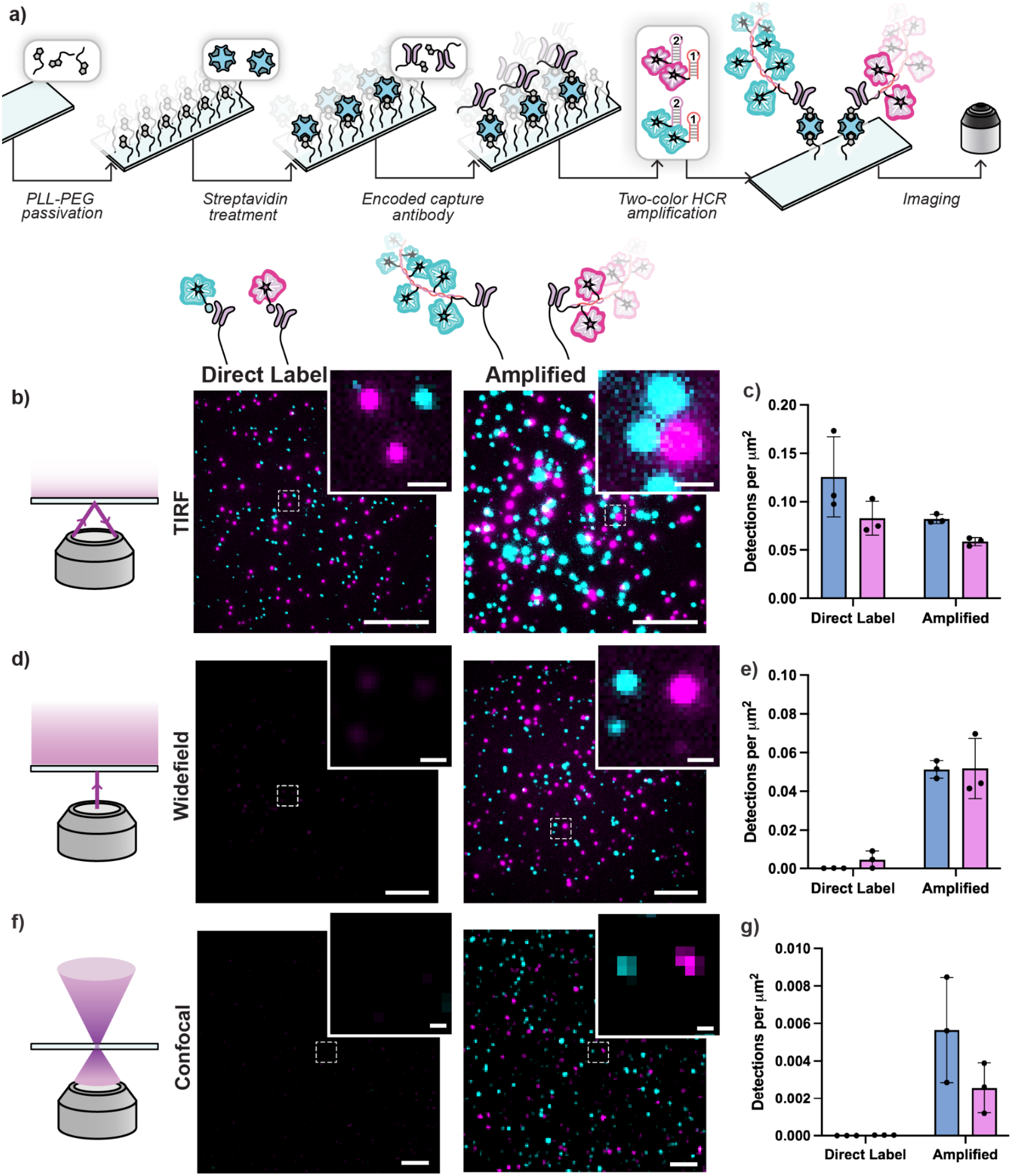
SAmPull enables the detection of labeled antibodies on a range of microscopes. a) Schematic workflow for the specific immobilization of biotinylated antibodies carrying DNA encoders and subsequent amplification of fluorescent signal using DNA hairpins. b) Representative images of immobilized antibodies carrying ATTO488- (cyan) and AF647- (magenta) tagged secondary nanobodies (direct label, left), or 488- and 647-DNA-amplified modules (amplified, right) imaged using TIRF microscopy. Images are contrast-matched with optimized contrast images available in **SI Figure 3**. Scale bars: 10 μm, insets: 1 μm. c) Mean density and standard deviation of 488 (pink) and 647 (blue) puncta for the dataset represented in (b), (n = 3 wells imaged across 16 FOVs). d-g) Comparative images and single-molecule density analysis when imaged by widefield (d-e) or confocal microscopy (f-g). Widefield scale bars: 10 μm, Confocal Scale bars: 20 μm.

Having established PLL-PEG treatment as a suitable method for streamlined surface passivation, we next focused on a signal amplification method to enable imaging of individual molecules with standard microscopes that have insufficient sensitivity for single-molecule detection. While several strategies are available, we chose an enzyme-free DNA-based method, HCR, because its straightforward workflow and reproducible, tunable signal amplification support quantitative, multiplexed detection [12–17]. In this approach, detection antibodies are labeled with a specific encoder carrying a short DNA strand (initiator) before addition to the sample. Pairs of complementary, fluorophore-tagged DNA hairpins are subsequently applied. Upon binding to the initiator strand, a cascade of rapid polymerization of the fluorescent hairpins is triggered. This results in the generation of a double-stranded DNA structure harboring multiple fluorophores localized at each antibody site (***Figure 2a***), with unreacted hairpins washed away.

To evaluate our capture and two-color detection strategy, we labeled two equimolar populations of the same biotinylated antibody with orthogonal HCR encoders. These were then immobilized on a PLL-PEG-treated 96-well plate via a streptavidin bridge, and fluorophore-tagged DNA hairpins targeting each encoder were added (***Figure 2a***). As a non-amplified comparison, we replaced the HCR encoders with fluorescently-tagged (ATTO488 and AF647) secondary nanobodies, using a protocol validated in our laboratory [18]. After incubating fluorescent hairpins for 90 minutes, TIRF microscopy revealed, individual puncta in both channels that were visibly brighter than spots arising from directly labeled nanobodies (***Figure 2b,c***).

Encouraged by the increased signal from the HCR amplification, we next repeated these measurements on a widefield microscope equipped with a 40×/0.75 numerical aperture (NA) air objective lens (***Figure 2d,e***), and a high-content screening system that uses spinning-disk confocal technology with a 20×/1.0 NA water objective lens (***Figure 2f,g***). As expected, the lower sensitivity of these microscopes precluded the detection of fluorophore-tagged nanobodies, whereas HCR amplification led to clearly distinguishable puncta in both channels via SAmPull detection (***Figure 2d-g***).

### SAmPull detection of disease-associated protein aggregates

We previously developed a modified single-molecule pulldown approach, STAPull, to specifically detect PD-relevant alpha-synuclein (aSyn) oligomers in a range of samples, including those formed from recombinant protein, from patient-derived cell lysates, and in human cerebrospinal fluid (CSF) [6]. To achieve oligomer-specific detection, two populations of the same monoclonal antibody were labeled with orthogonal fluorophores, which generated dual-colored puncta from aggregates, where multiple copies of the same epitope were present, but not from monomer. Despite its ability to specifically detect individual protein aggregates, STAPull is inherently low throughput, and requires sensitive TIRF microscopy, precluding its clinical use for disease detection and monitoring.

To increase both the throughput of STAPull and its utility on non-specialist microscopes, we used SAmPull to distinguish aSyn oligomers and fibrils from monomeric aSyn using an analogous two-color approach with two orthogonal HCR probes (***Figure 3a***). Detection was performed on the high-content screening system (***Figure 3b***), and whereas monomeric aSyn produced a similar number of mean coincident events to buffer alone (1.26×10^−5^ ± 6.40×10^−6^ and 1.44×10^−5^ ± 2.70×10^−6^ puncta µm^−2^ (mean ± S.D., n = 3), respectively), oligomers and fibrils generated significantly more coincident puncta (1.83×10^−4^ ± 5.14×10^−5^ and 2.59×10^−4^ ± 1.02×10^−4^ puncta µm^−2^ (mean ± S.D., n = 3), respectively). Intensity analysis further revealed a high-intensity subpopulation in the fibril sample, which was largely absent in the oligomer preparation. The median integrated intensity of fibrils detected (4045 photons) was 2.5 times brighter than the median oligomer intensity (1334 photons) and 87% of fibrils detected were brighter than the median oligomer, suggesting that further intensity-based stratification is possible (***Figure 3c***). This capability was readily translated to both widefield and structured illumination imaging modalities, enabling acquisition speed and resolution to be tuned as required (***SI Figure 4***). Owing to the speed and reduced magnification of the high-content screening system, imaging 90% of a well in a 96-well plate took approximately 2 minutes. This represents a substantial improvement in throughput, as imaging an equivalent area on a TIRF microscope would require ~7 hours.

**Figure 3:**
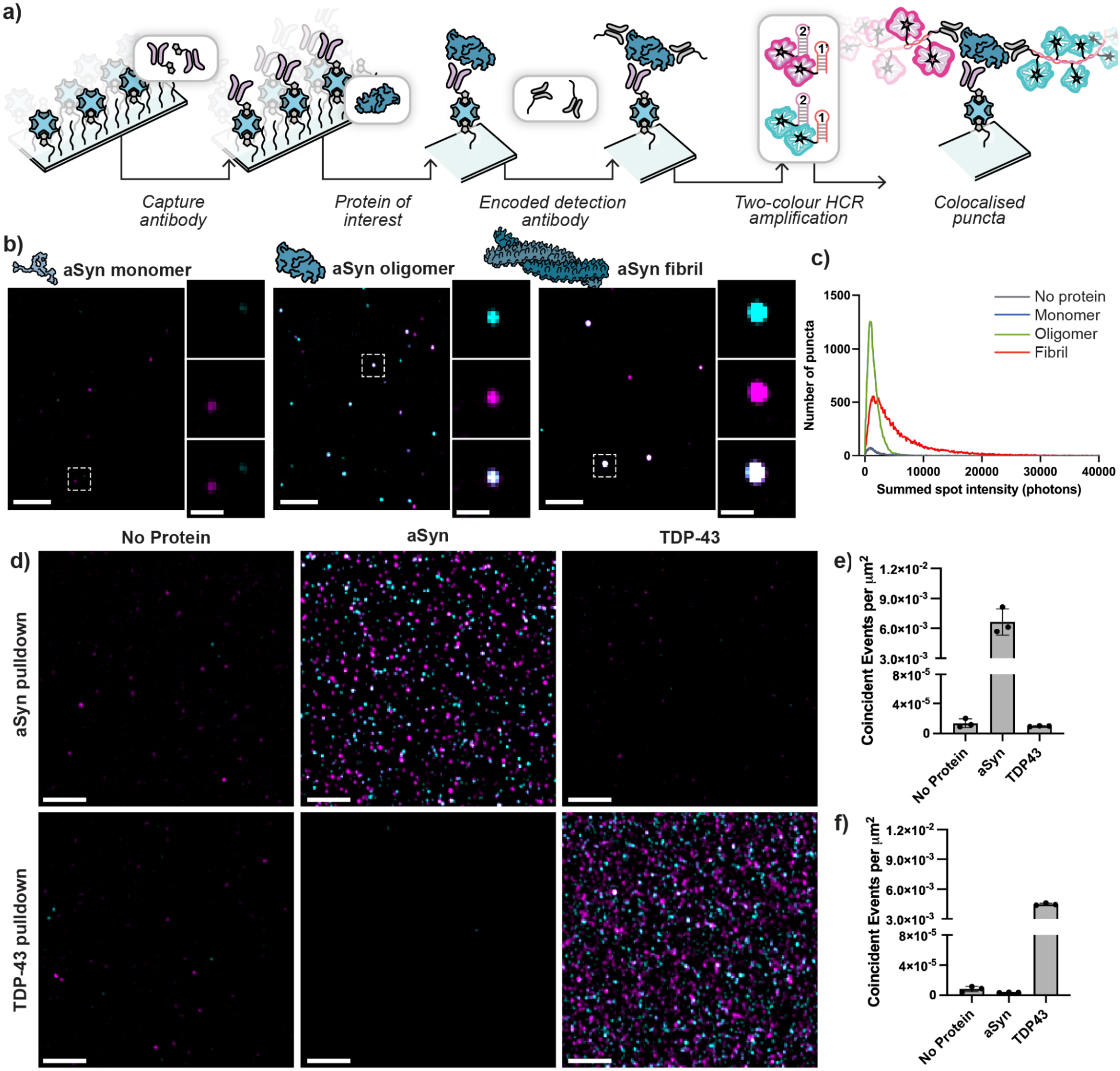
SAmPull detection of aSyn and TDP-43 protein aggregates formed from recombinantly expressed protein. a) Schematic workflow for the two-color detection of protein aggregates using SAmPull. Biotinylated capture antibodies were immobilized via a streptavidin bridge before a sample containing the protein of interest was added to the surface. Detection antibodies carrying HCR encoders were then added to captured protein aggregates. Orthogonal DNA hairpins carrying 488- or 647-excitable fluorophores were then added to produce amplified two-color fluorescent signal. b) Representative confocal images of merged 488 (cyan) and 647 (magenta) signal for aSyn monomer, oligomers or fibrils detected by SAmPull with single-channel and merged insets. Scale bars 20 µm, insets 5 µm. c) Distribution of the integrated intensity of coincident events detected by SAmPull on surfaces treated with no protein (grey), monomer (blue), oligomers (green) or fibrils (red). d) Representative confocal images of signal detected by SAmPull after no protein, aSyn, or TDP-43 was added to surfaces prepared with anti-aSyn (top) or anti-TDP-43 (bottom) antibodies. Scale bars 20 µm. e-f) Quantification of the number of coincident events detected on surfaces prepared with aSyn (e) or TDP-43 (f) targeting antibodies (n = 3 wells, with 121 FOVs per well).

We next assessed the specificity of SAmPull for the target protein using TAR DNA-binding protein 43 (TDP-43) aggregates, which are present in the majority of ALS cases and represent a distinct proteinopathy from aSyn [19]. TDP-43 therefore provides a stringent test of whether an aSyn-specific two-color coincidence detection approach reports genuine target-specific aggregates rather than non-specific antibody binding, unintended cross-hybridization amplification, or surface artefacts. When aSyn-specific antibodies were used, dual-colored puncta were generated only in the presence of aSyn aggregates, with negligible coincident signal when challenged instead with TDP-43 aggregates or buffer controls (***Figure 3d,e***). Conversely, TDP-43-specific antibodies detected only TDP-43 species and produced no significant signal above baseline for aSyn (***Figure 3d,f***). This corresponded to a 683-fold enrichment of coincident puncta for the matched aSyn antibody-target and 1200-fold for TDP-43 when compared with the mismatched controls (***Figure 3e,f***). Together, these results demonstrate that SAmPull retains the epitope-driven specificity of STAPull while substantially increasing throughput, and that it can be readily adapted for different aggregating proteins or protein complexes simply by exchanging the antibody pair.

### SAmPull detection of disease-associated protein aggregates in human biofluids

Having demonstrated that SAmPull can detect aSyn and TDP-43 oligomers *in vitro*, we next sought to determine whether aggregates could be detected in human biofluids. We have previously shown that neurodegenerative disease-associated aggregates are elevated in patient CSF using both thioflavin-T-based Single Aggregate Visualization by Enhancement (SAVE) imaging and STAPull [6, 20]. CSF collection, however, requires invasive lumbar puncture, which is poorly tolerated by patients and must be performed by a specialist. These constraints limit the practical utility of such assays for screening or disease monitoring. Blood serum or plasma would offer a more accessible alternative, but presents its own challenges. First, the concentration of aggregates may be lower, owing to dilution of CSF-derived material into the blood, and second, serum and plasma are likely to contain higher levels of total protein and other biomolecules that may interfere with detection [21, 22]. Nevertheless, other approaches, including a modified seed amplification assay, have successfully identified seed-competent aggregates in serum from patients with PD [23].

To assess the feasibility of detecting both TDP-43 and aSyn oligomers in plasma, we spiked recombinantly-formed aggregates into plasma donated by a healthy individual and used our two-color SAmPull approach to detect them. Even in the absence of spiked aggregates, we were able to detect an endogenous aggregate population in the healthy control plasma (***Figure 4a,b***). This was not unexpected, as we and others have previously reported the presence of oligomers in healthy control samples [6, 24]. By using the endogenous aSyn population in the plasma as a blank reading, we calculated the limit of detection (LoD) to be 2.0×10^−4^ coincident puncta µm^−2^, which corresponds to 42.0 fM of spiked aSyn oligomers. For TDP-43, we calculated an LoD of 1.7×10^−4^ coincident puncta µm^−2^, corresponding to 12.2 pM of TDP-43 aggregates. These values are based on the pre-incubation monomer concentrations and will therefore underestimate the true aggregate detection sensitivity. Analysis of the upper concentration limit showed a linear increase in aSyn detection up to 100 pM (1.26×10^−2^ ± 1×10^−3^ coincident puncta per µm^−2^) (***SI Figure 5***). At high densities, over 500,000 individual oligomers can be detected per well in just 2 minutes of imaging. Pairing this imaging speed with a broad working range, our assay is well suited to detecting rare sub-populations of disease-associated oligomers in a background dominated by healthy physiological protein.

**Figure 4.**
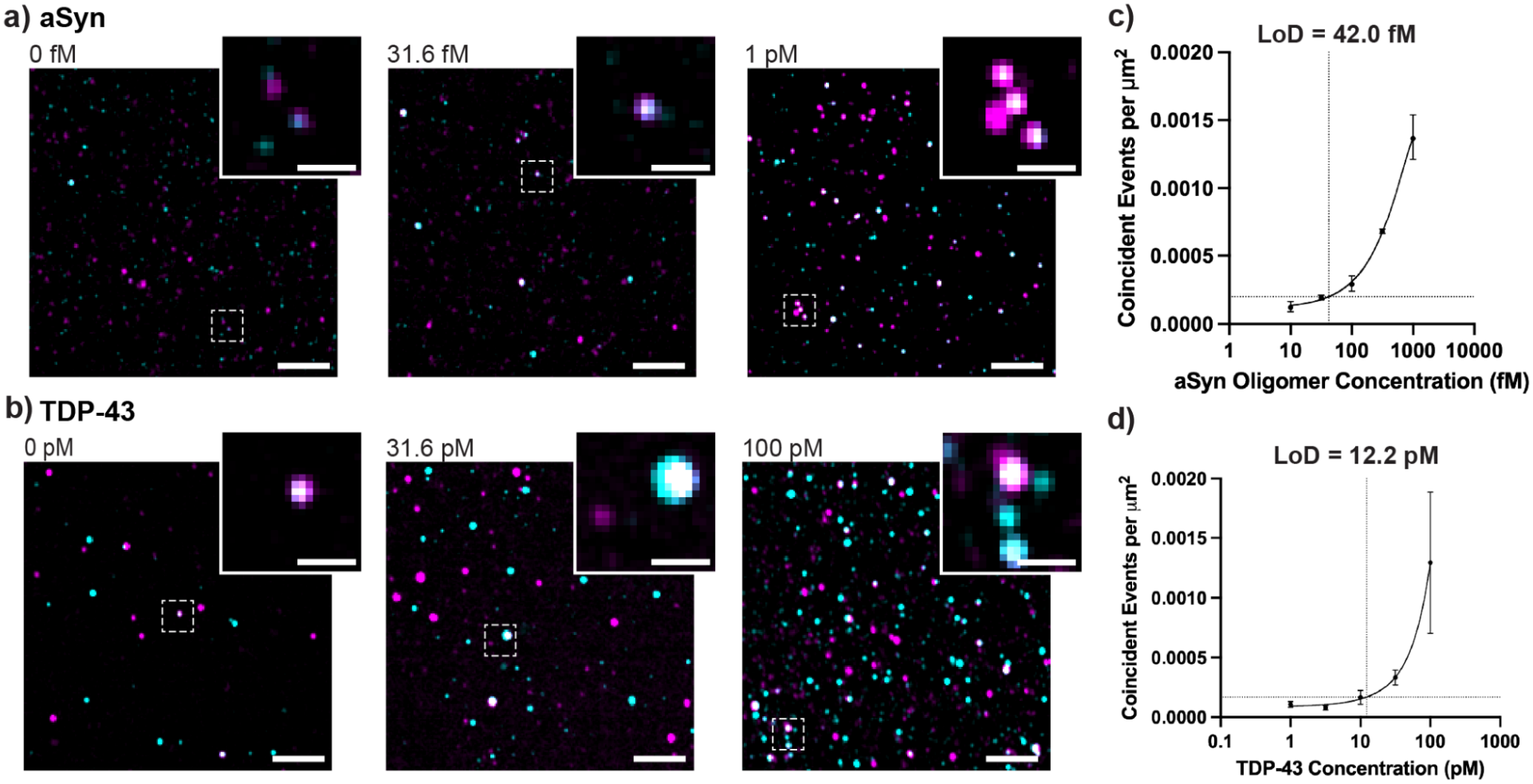
Detection of aSyn and TDP-43 oligomers in biofluid. a) Representative two-colour SAmPull images of aSyn oligomers spiked at different concentrations into healthy control blood plasma. Scale bars: 20 µm, insets 5 µm. b) Representative two-colour SAmPull images of TDP-43 aggregates spiked at different concentrations into healthy control blood plasma. c) Quantification of coincident events detected as a function of aSyn concentration, and d) equivalent analysis for TDP-43 aggregates. Dashed lines indicate the limit of detection.

## Conclusion

In conclusion, we have developed SAmPull, a single-molecule pulldown assay that can be implemented on both high-throughput and widely available microscopes, rather than bespoke TIRF instruments. By combining a PLL-PEG-based passivation strategy, which is compatible with multi-well plates, with enzyme-free HCR signal amplification, SAmPull achieves low background, high fluorescence signal, and reliable single-molecule detection in standard multi-well formats. We have validated the approach across multiple imaging platforms, including a high-content Opera Phenix Plus™ spinning-disk confocal system, and basic widefield microscope, demonstrating that the requirement for specialised optical configurations can be removed without sacrificing sensitivity.

Using a two-color strategy, we have further shown that SAmPull can detect protein-specific oligomeric and fibrillar species *in vitro* while retaining morphological detail discernible by intensity-based analyses. The high sensitivity of SAmPull was demonstrated to fall within a physiologically relevant femtomolar-to-picomolar range, enabling detection of rare endogenous protein aggregates in a human plasma sample in addition to spiked recombinant protein that scaled with concentration. By exchanging the antibodies used, we applied SAmPull to two different aggregation-prone proteins, illustrating that the same approach can be used to interrogate other biological samples at the single-molecule level.

Taken together, these capabilities position SAmPull as a general, scalable platform for single-molecule analysis. By lowering technical and cost barriers, it has the potential to democratise single-molecule pulldown assays and extend their use from specialist biophysics laboratories into routine biology, clinical, and industrial settings. The combination of single-particle sensitivity, plate-based throughput, and compatibility with heterogeneous samples opens opportunities for larger-scale screening of patient biofluids, high-content profiling of protein complexes, and future single-molecule drug discovery campaigns targeting protein aggregation and other nanoscale biomarkers.

## Materials and Methods

### Antibodies and antibody labeling

The biotinylated capture antibodies used in this work were as follows: for aSyn capture, LB509 (Biolegend, 807710) was used, and for TDP-43 capture 3H8 (Novus, NBP1-92695B) was used. The detection antibodies used in this work were as follows: for aSyn detection MJFR-14-6-4-2 (abcam, ab209538), and for TDP-43 detection 16A22 (proteintech, 80002-1-RR) was used. For experiments in (***Figure 2***), biotin-MJFR-14-6-4-2 (abcam, 227047) was used. The secondary nanobodies used in this work were anti-Rabbit Fluotag-X2 conjugated to Alexa Fluor 647 or ATTO 488 (N2402).

### Surface preparation and functionalisation

PLL-PEG functionalised coverslips were prepared as follows. Glass coverlips (24×60 mm; VWR 631-1339) were submerged in 0.22 µm filtered (Merck Millipore, SLGP033RS) KOH (1M) for 20 minutes to provide a negatively charged surface for electrostatic adhesion of PLL-PEG. Coverslips were then rinsed in ultrapure H_2_O before being submerged in HPLC-grade ethanol for 10 minutes, then rinsed again in ultrapure H_2_O. To remove remaining contaminants from the coverslips, they were then subjected to argon plasma cleaning for 45 minutes (Diener electronic, Zepto). Immediately after plasma cleaning, 8-well incubation chambers (Grace Bio-labs, 204908) were fixed to coverslips. PLL-PEG (PLL(20)-g[3.5]-PEG(2)/PEG(3.4)-biotin; SuSoS) was prepared in 0.02 µm filtered NaCl solution (10 mM) to a concentration of 0.1 mg/mL. To functionalize the glass surface, 100 uL of this solution was added to wells for 1 hour or overnight (16 hours) as required for SAmPull amplification and imaging to occur on the same day. Subsequently, the PLL-PEG solution was removed from wells and washed 2 times with 100 µL 0.02 µm filtered NaCl solution (10 mM) and 2 times with 0.02 µm (Whatman, FIL2824) filtered H_2_O. For the functionalization of 96-well plates, the same steps were followed as for coverslip functionalization. 200 µL of 0.22 µm filtered KOH (1M) was added to each well and incubated for 20 minutes, before washing 3 times with 200 µL of ultrapure H_2_O. 200 µL of ethanol was added for 10 minutes, then washed 3 times with 200 µL of ultrapure H_2_O. The plate was then argon plasma cleaned for 45 minutes. 100 µL of PLL-PEG (0.1 mg/mL) was added to each well and incubated for 1 hour or overnight (16 hours) as required to ensure sample incubation and imaging can be completed the same day. Subsequently, the PLL-PEG solution was removed from wells and washed 2 times with 0.02 µm filtered 100 µL NaCl solution (10 mM) and 2 times with 0.02 µm filtered H_2_O.

In order to specifically enrich the surface with the target species, the PLL-PEG-coated surfaces were further functionalized with streptavidin, then with a biotinylated capture antibody. Streptavidin stored in T50 buffer (10 mM Tris-HCl (pH 8) with 50 mM NaCl) was diluted in 0.02 µm filtered H_2_O to 100 nM. Biotinylated capture antibodies were diluted to 10 nM in 0.02 µm filtered PBS. After removing and washing PLL-PEG from wells, 100 µL of streptavidin (100 nM) was added and incubated for 10 minutes. After this time, the streptavidin was removed from each well and washed 3 times with 0.02 µm filtered dH_2_O and 1 time with 0.02 µm filtered PBS. 100 µL of the capture antibody (10 nM) was subsequently added to wells for 10 minutes before being washed 3 times with 0.02 µm filtered PBS. Samples were then diluted to the appropriate concentration, and 100 µL was added to the functionalized surface. Recombinant protein samples were incubated on the surface for 20 minutes whilst biofluids were incubated overnight (16 hours). After the allotted incubation time, the sample was removed, and wells were washed 3 times with 100 µL of 0.02 µm filtered PBS.

### SAmPull HCR amplification

In order to achieve localized fluorescence amplification, HCR™ Gold IF (Molecular Instruments) kits were used. Monoclonal detection antibodies (1.67 µM) were combined with HCR™ HiFi Encoders. This provides orthogonal DNA barcoding of the detection antibodies, allowing two-colour detection of protein complexes. Encoded detection antibodies were then added to the functionalized surface for 20 minutes. Wells were subsequently washed 2 times with 100 µL of PBS supplemented with 0.1% tween-20 (PBST), 2 times with HCR™ Antibody Wash Buffer, then a further two times with PBST. Orthogonal HCR™ Gold Amplifiers, labeled with AF647 or AF488, were prepared according to supplier instructions, then added to the wells for 90 minutes to amplify fluorescent signal. After 90 minutes, wells were washed 3 times with 100 µL of HCR Gold IF™ Amplifier Wash Buffer, then 3 times with 0.02 µm filtered PBS for imaging.

### STAPull labeling

PLL-PEG functionalised glass coverslips were prepared as described above. Following samples incubation, wells were washed 3 times with 0.02 μm filtered PBS. Two separate 30 nM detection antibody preparations were pre-incubated in the dark for 1 hour at room temperature with 75 nM of either anti-rabbit IgG ATTO488 or AF647 FluoTag-X2 secondary nanobody (NanoTag Biotechnologies, N2402). The pre-incubation products were combined and diluted to the relevant final working concentration in PBS and 100 uL was applied per well for 30 minutes. Wells were washed 4 times with PBS and imaged immediately.

### Recombinant aSyn

Commercially available recombinant human aSyn monomers, oligomers, and preformed fibrils were used in this study (StressMarq Biosciences catalog no. SPR-321, SPR-484, and SPR-322, respectively). Upon receipt, recombinant protein was aliquoted into single-use vials at a concentration of 10 μM (monomers and fibrils) or 138 μM (oligomers), flash frozen in liquid nitrogen, and stored at −70 °C. Vials were thawed on ice at time of use and diluted to working concentration in Protein LoBind Eppendorf tubes using 0.02 μm-filtered PBS.

### Recombinant TDP-43

Carrier-free human recombinant TDP-43 protein was sourced from R&D Systems (Catalog number AP-190-100). Upon receipt, protein was aliquoted into single-use vials, flash frozen in liquid nitrogen, and stored at −70 °C. Monomeric protein was thawed and incubated at 5.9 μM for 18 hours at room temperature to promote aggregate formation. The resulting heterogeneous mix of monomeric and oligomeric species was diluted to required working concentration in Protein LoBind Eppendorf tubes using 0.02 μm-filtered PBS immediately prior to use.

### Biological samples

For the spiked plasma work, whole blood was collected from a healthy volunteer at the University of Edinburgh following informed consent and ethical approval (21-EMREC-041). 40 mL of freshly drawn blood was collected into tubes containing 4 mL 3.8% sodium citrate (25116, Sigma) to prevent coagulation. Cells were pelleted by 20 min centrifugation at 350 xg, and the resulting plasma supernatant was recovered, aliquoted into single-use vials, flash frozen in liquid nitrogen and stored at −70 °C.

### TIRF Microscopy

TIRF microscopy was carried out on an ONI Nanoimager (***Figure 1*, *SI Figure 2***) or on a custom-built microscope capable of TIRF and widefield imaging in multi-well plates.

The ONI Nanoimager was equipped with a 100×/1.4 NA Oil immersion objective lens and OCRA-Flash 4.0 V3 sCMOS camera. Samples were exposed sequentially to 638 and 488 nm excitation at laser power densities of 1.7 and 1.1 Wcm^−2^ respectively, by TIR using a 53.5° illumination angle for visualization of Alexa Fluor 647, ATTO 488, and similar fluorophores accordingly. The resultant emission was split with a 640-nm dichroic, projecting emission above and below this wavelength onto different regions of the camera chip for dual-channel viewing. Each field of view (FOV) was imaged for 10 frames at a rate of 20 frames s^−1^ in an 8 × 8 grid of 200 µm-spaced FOVs was captured per condition to account for any region specific variations.

Samples imaged with the custom-built single-molecule TIRF microscope were collected using a multiple wavelength laser system (Stradus VersaLase, Vortran, USA) fibreoptic collected in a protected silver reflective collimator (RC12FC-P0, ThorLabs, USA) aligned and directed parallel to the optical axis at the edge of a 60×/1.49 NA Oil TIRF objective lens (CFI Apochromat TIRF 60XC Oil, Nikon, Japan), mounted on an inverted Nikon Eclipse Ti2 microscope (Nikon, Japan). A small amount of low autofluorescence immersion oil (MOIL-30, ThorLabs, USA) was applied to the objective lens before imaging. The microscope was fitted with the Nikon Perfect Focus System (PFS) which maintains z-position and reduces drift during imaging. Each field of view (FOV) was imaged for 20 frames at a rate of 50 frames s^−1^ sequentially with 639 and 488 nm excitation at power density of 13.7 and 7.5 Wcm^−2^ respectively. The collected fluorescence was transmitted through a dichroic mirror (DI03-R405/488/561/635-t1, Semrock, USA), passed through the appropriate filters (639 nm: FF01-432/515/595/730-25, LP02-647RU-25 [Semrock, USA], 488 nm: BLP01-488R-25 [Semrock, USA]), and recorded on an EMCCD camera (iXon Ultra 897, Andor). An 8 × 8 grid of 200 µm-spaced FOVs was captured per condition to account for any region specific variations using the open-source microscopy platform Micromanager.

### Widefield Epifluorescence Microscopy

Samples imaged in widefield were collected using the same custom-build single-molecule TIRF microscope with beams aligned on the back focal plane of an 40×/0.75 NA Air objective lens (UPlanFL, Olympus). Each field of view (FOV) was imaged for 20 frames at a rate of 50 frames s^−1^ sequentially with 639 and 488 nm excitation at a power density of 40.1 and 21.2 Wcm^−2^ respectively.

### Spinning Disc Confocal Microscopy

Samples imaged in confocal were collected with Opera Phenix Plus™ High-Content spinning disc confocal microscope (Revvity) using a 20×/1.0 NA Water objective (Zeiss). An automated workflow was used to scan an 11 × 11 grid of 650 µm FOVs per well with 2 % overlap and single plane. Images were captured with a 0.593 µm pixel size using two OEM Andor Zyla variant sCMOS cameras. For detection of Alexa Fluor 647 and similar fluorophores, the sample was excited at 640 nm for 300 ms with laser power density of 21.7 Wcm^−2^ and emission between 650 and 760 nm was collected. For detection of ATTO 488 and similar fluorophores, the sample was excited at 488 nm for 300 ms with laser power density of 23.2 Wcm^−2^ and emission between 500 and 550 nm was detected.

### Structured Illumination Microscopy (SIM)

Samples imaged in SIM were collected using an NL CORE microscope (Northern Light Microscopy, UK) equipped with a 40×/0.95 NA Air objective lens using the NL CONNECT acquisition platform. Each field of view was imaged as a single plane with an exposure time of 70 ms, sequentially with 488 nm at 0.9 Wcm^−2^ and 640 nm at 2.6 Wcm^−2^ excitation. Images were captured with a 0.114-µm pixel size using a CMOS camera (ORCAFlash 4.0 LT3, Hamamatsu). Raw SIM data was reconstructed using the fairSIM plugin in ImageJ using the following parameters: background subtraction=90, beams=2, angles=3, phases=3.[25] Optical transfer functions were approximated using 0.95 NA with emission wavelengths of 525 and 670 nm for ATTO 488 and Alexa Fluor 647 respectively. Richardson-Lucy (RL) iterative deconvolution filters were applied for input and output of the final reconstructions.

### Image analysis and statistics

#### Particle detection and colocalisation

Particle detection and colocalization were performed using a custom Python script (DOI: 10.5281/zenodo.24826500). Images obtained from the Opera Phenix Plus™ High-Content spinning disc confocal microscope were analysed as follows. Individual FOVs were first cropped to remove overlapping areas. A rolling ball background subtraction was then carried out before a fixed threshold was applied to generate binary images. At this point, very large particles arising due to fluorescent artefacts were removed from analysis. After removal of very large particles, a watershed was applied to particles larger than 20 pixels to separate any directly adjacent spots. After this the number of particles in each channel was counted. Coincident particles were identified by overlaying binary images from each channel. Particles were counted as coincident if the centre point of both spots lay inside the spot area of the opposite channel and were no further than 1 pixel removed from each other. To account for coincident events arising by chance, the 647 channel was rotated 180° and the coincidence test was applied in the same way as before. The number of chance coincident events was then subtracted from the number of observed coincident events. The number of coincident events per well was then calculated by summing across all FOVs analysed. The 9 FOVs at the centre of every well were excluded from analysis due to the presence of fluorescent artefacts. In data sets where obvious and consistent marks were observed, (e.g due to pipette tip touching the surface) these FOVs were also excluded from analysis. The maximum number of FOVs removed from a dataset was 18 and where FOVs were removed, the same FOVs were removed from every well in the dataset.

Images obtained from TIRF and widefield microscopes were analysed as follows. First a crop was applied to exclude areas that presented uneven illumination. A rolling ball background subtraction was then carried out and a gaussian blur was applied to datasets that contained very bright spots. A fixed threshold was then applied to each channel and particles were counted from the binary images created. Spots that were 1 particle in size were removed from analysis.

#### Intensity analysis

Spot intensities, in ADU, were obtained from raw images before background subtraction. Integrated intensity values were calculated by summing the intensity, in photons, of all pixels within a spot. Intensities were converted to photons using the formula:

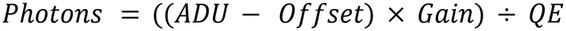

Where ADU is the intensity of the pixel, Offset is the baseline bias level of the camera, Gain is the camera conversion gain factor, and QE is the quantum efficiency of the camera at the specific wavelength measured.

#### LoD analysis

LoDs were calculated by spiking recombinant aSyn oligomers or aggregated TDP-43 monomer into blood plasma collected from a healthy volunteer. A serial dilution of recombinant protein was prepared at a concentration pre-adjusted to yield the reported final working concentration following 8-fold dilution into blood plasma (10 fM - 1 pM for aSyn, 1 pM to 100 pM for TDP-43). Aggregate numbers were determined via two-colour SAmPull as above. The limit of blank (LoB), which, here, corresponds to the highest number of aggregates expected to be detected in blood plasma diluted 8-fold in PBS, was calculated as.

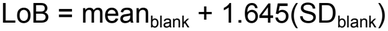

The LoD, which denotes the lowest concentration of spiked recombinant aggregates that can be reliably distinguished from the LOB was calculated as

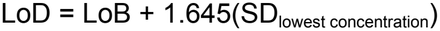

The spiked protein concentration corresponding to the LoD was then derived from a standard curve obtained by fitting a second-order polynomial to the data.[26]

## Acknowledgements

The single-molecule instrument used in this study was funded by the UK Dementia Research Institute, UCB Biopharmaceuticals, and a donation from Dr Jim Love. The Opera Phenix Plus™ used in this study is supported by the Institute for Regeneration and Repair High-Content Screening Facility at the University of Edinburgh. We thank Professor Adriano Rossi and Dr Anuruddika Fernando for assistance in healthy blood collection. Funding: This work was supported by an MND Association Lady Edith Wolfson Junior Non-Clinical Research Fellowship Saleeb/Oct22/980-799 (R.S.S.), an AMED-MRC grant MR/X021564/1 (D.C.E.), an EPSRC CASE PhD studentship part-funded by UCB Biopharmaceuticals (R.F.), an EPSRC IAA part-funded by UCB Biopharmaceuticals (K.M.B., D.C.E.), Scottish Funding Council Proof-of-Concept Funding (project code: H26011) (D.C.E., M.H.H.), and a CSO EPD Fellowship EPD/26/245 (D.C.E).

## Data Availability Statement

All data and software needed to evaluate the conclusions in the paper are present in the Supplementary Materials and/or shared via data repository. Raw data and single-molecule detection code will be made available at DOI:10.5281/zenodo.24826500.

## References

[1] A. Jain, R. Liu, B. Ramani, et al., “Probing cellular protein complexes using single-molecule pull-down,” Nature 473 (2011): 484–488, 10.1038/nature10016.

[2] A. Jain, E. Arauz, V. Aggarwal, N. Ikon, J. Chen, T. Ha, “Stoichiometry and assembly of mTOR complexes revealed by single-molecule pulldown,” Proceedings of the National Academy of Sciences 111 (2014): 17833–17838, 10.1073/pnas.1419425111.

[3] V. Aggarwal, T. Ha, “Single-molecule fluorescence microscopy of native macromolecular complexes,” Current Opinion in Structural Biology 41 (2016): 225–232, 10.1016/j.sbi.2016.09.006.

[4] H.-W. Lee, T. Kyung, J. Yoo, et al., “Real-time single-molecule co-immunoprecipitation analyses reveal cancer-specific Ras signalling dynamics,” Nature Communications 4 (2013): 1505, 10.1038/ncomms2507.

[5] M. Fareh, L. Loeff, M. Szczepaniak, A. C. Haagsma, K.-H. Yeom, C. Joo, “Single-molecule pull-down for investigating protein–nucleic acid interactions,” Methods 105 (2016): 99–108, 10.1016/j.ymeth.2016.03.022.

[6] R. S. Saleeb, C. Leighton, J.-E. Lee, et al., “Two-color coincidence single-molecule pulldown for the specific detection of disease-associated protein aggregates,” Science Advances 9 (2023): eadi7359, 10.1126/sciadv.adi7359.

[7] D. Emin, Y. P. Zhang, E. Lobanova, et al., “Small soluble α-synuclein aggregates are the toxic species in Parkinson’s disease,” Nature Communications 13 (2022): 5512, 10.1038/s41467-022-33252-6.

[8] S. Chen, L. Li, C. Zhao, J. Zheng, “Surface hydration: Principles and applications toward low-fouling/nonfouling biomaterials,” Polymer 51 (2010): 5283–5293, 10.1016/j.polymer.2010.08.022.

[9] “Improved Imaging Surface for Quantitative Single-Molecule Microscopy | ACS Applied Materials & Interfaces | ACS Publications,” can be found under https://pubs.acs.org/aamick/article/16/28/37255/138005/Improved-Imaging-Surface-for-Quantitative-Single (accessed 22 October 2026), n.d.

[10] A. N. Gonneville, A. E. Ward, N. R. Naidoo, F. N. Barrera, R. Lamichhane, “Rapid and improved surface passivation method for Single-Molecule experiments,” Methods 247 (2026): 95–106, 10.1016/j.ymeth.2026.01.003.

[11] G. L. Kenausis, J. Vörös, D. L. Elbert, et al., “Poly(l-lysine)-g-Poly(ethylene glycol) Layers on Metal Oxide Surfaces: Attachment Mechanism and Effects of Polymer Architecture on Resistance to Protein Adsorption,” The Journal of Physical Chemistry B 104 (2000): 3298–3309, 10.1021/jp993359m.

[12] H. Yeon, Y. Cho, J. Seo, Y. Sim, J.-B. Chang, “Simultaneous amplification of multiple immunofluorescence signals via cyclic staining of target molecules using mutually cross-adsorbed antibodies,” Scientific Reports 12 (2022): 8780, 10.1038/s41598-022-12808-y.

[13] Y. Zhang, A. Gambardella, M. Üçüncü, et al., “Multifunctional, histidine-tagged polymers: antibody conjugation and signal amplification,” Chemical Communications 56 (2020): 13856–13859, 10.1039/d0cc04591h.

[14] D. Kern, M. Collins, T. Fultz, et al., “An enhanced-sensitivity branched-DNA assay for quantification of human immunodeficiency virus type 1 RNA in plasma,” Journal of Clinical Microbiology 34 (1996): 3196–3202, 10.1128/jcm.34.12.3196-3202.1996.

[15] B. Schweitzer, S. Wiltshire, J. Lambert, et al., “Immunoassays with rolling circle DNA amplification: A versatile platform for ultrasensitive antigen detection,” Proceedings of the National Academy of Sciences 97 (2000): 10113–10119, 10.1073/pnas.170237197.

[16] B. Hunyady, K. Krempels, G. Harta, E. Mezey, “Immunohistochemical signal amplification by catalyzed reporter deposition and its application in double immunostaining.,” Journal of Histochemistry & Cytochemistry 44 (1996): 1353–1362, 10.1177/44.12.8985127.

[17] M. Schwarzkopf, M. C. Liu, S. J. Schulte, et al., “Hybridization chain reaction enables a unified approach to multiplexed, quantitative, high-resolution immunohistochemistry and in situ hybridization,” Development 148 (2021): dev199847, 10.1242/dev.199847.

[18] R. Saleeb, J. O’Shaughnessy, R. Ferguson, C. T. Adams, M. H. Horrocks, “Single-molecule validation and optimised protocols for the use of secondary nanobodies in multiplexed immunoassays,” Journal of Microscopy 301 (2026): 422–436, 10.1111/jmi.70059.

[19] E. M. J. de Boer, V. K. Orie, T. Williams, et al., “TDP-43 proteinopathies: a new wave of neurodegenerative diseases,” *Journal of Neurology*, Neurosurgery & Psychiatry 92 (2021): 86–95, 10.1136/jnnp-2020-322983.

[20] M. H. Horrocks, S. F. Lee, S. Gandhi, et al., “Single-Molecule Imaging of Individual Amyloid Protein Aggregates in Human Biofluids,” ACS Chemical Neuroscience 7 (2016): 399–406, 10.1021/acschemneuro.5b00324.

[21] Y. Seino, T. Nakamura, T. Kawarabayashi, et al., “Cerebrospinal Fluid and Plasma Biomarkers in Neurodegenerative Diseases,” Journal of Alzheimer’s Disease 68 (2019): 395–404, 10.3233/JAD-181152.

[22] N. Czarniak, J. Kamińska, J. Matowicka-Karna, O. M. Koper-Lenkiewicz, “Cerebrospinal Fluid–Basic Concepts Review,” Biomedicines 11 (2023): 1461, 10.3390/biomedicines11051461.

[23] A. Okuzumi, T. Hatano, G. Matsumoto, et al., “Propagative α-synuclein seeds as serum biomarkers for synucleinopathies,” Nature Medicine 29 (2023): 1448–1455, 10.1038/s41591-023-02358-9.

[24] Y. P. Zhang, E. Lobanova, D. Emin, et al., “Imaging Protein Aggregates in Parkinson’s Disease Serum Using Aptamer-Assisted Single-Molecule Pull-Down,” Analytical Chemistry 95 (2023): 15254–15263, 10.1021/acs.analchem.3c02515.

[25] M. Müller, V. Mönkemöller, S. Hennig, W. Hübner, T. Huser, “Open-source image reconstruction of super-resolution structured illumination microscopy data in ImageJ,” Nature Communications 7 (2016): 10980, 10.1038/ncomms10980.

[26] D. A. Armbruster, T. Pry, “Limit of Blank, Limit of Detection and Limit of Quantitation,” The Clinical Biochemist Reviews 29 (2008): S49–S52.

