## Supplementary Information for "SAmPull: Single-Molecule Amplified Pulldown for High-Throughput Detection of Neurodegenerative Disease Associated Protein Aggregates"

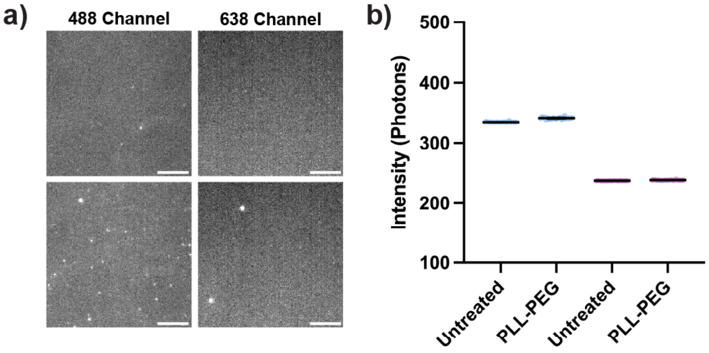


***SI Figure 1. PLL-PEG autofluorescence characterisation.*** *The baseline autofluorescence of coverglass immersed in PBS both with and without PLL-PEG coating. (a) Representative average z-projections of three 50 ms exposures with 488 nm or 638 nm using TIRF illumination. Individual channels are contrast matched (600-850 and 470-600 grey value display range for 488 and 647, respectively). Scale bars are 5 µm. (b) Dot plot with mean line and standard deviation shown for the mean intensity per image across 25 technical replicates for the dataset presented in (a).*

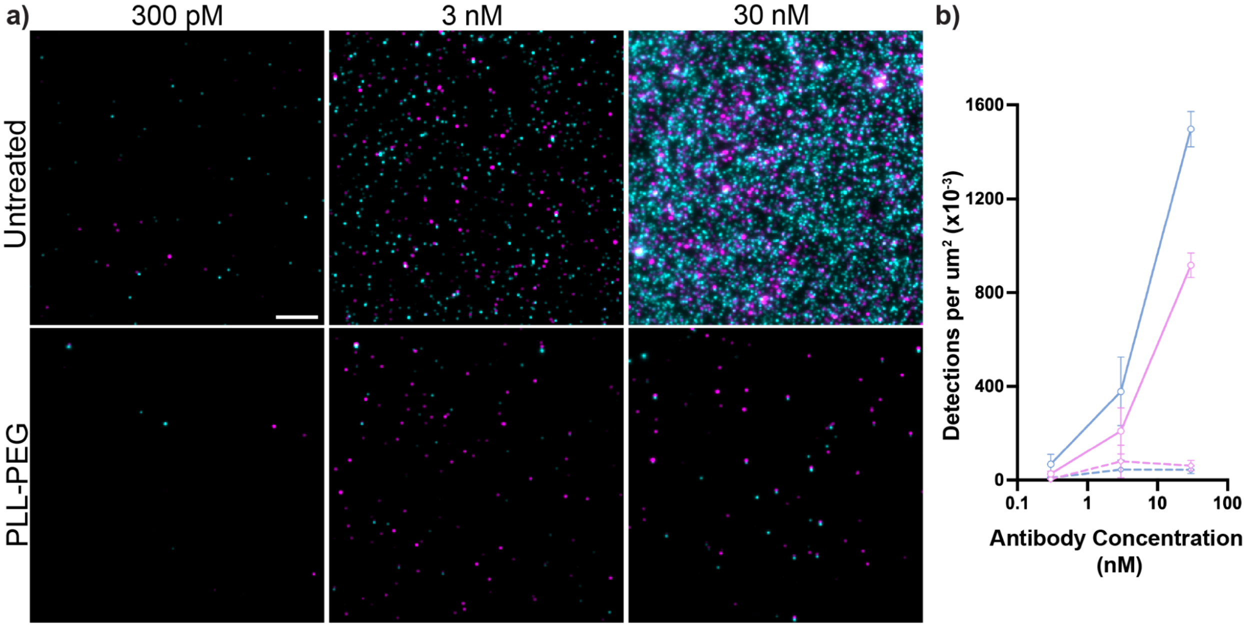


***SI Figure 2. Characterization of PLL-PEG passivation.*** *a) Representative TIRF images of non-specific binding of Alexa Fluor 488 (AF488)- and Alexa Fluor (AF647)-labeled antibodies on untreated and PLL-PEG treated surfaces. Scale bars 5 µm. b) Quantification of the number of*

*puncta detected in the 488 (blue) and 647 (pink) channels on untreated (solid lines) and PLL-PEG treated (dashed lines) surfaces.*

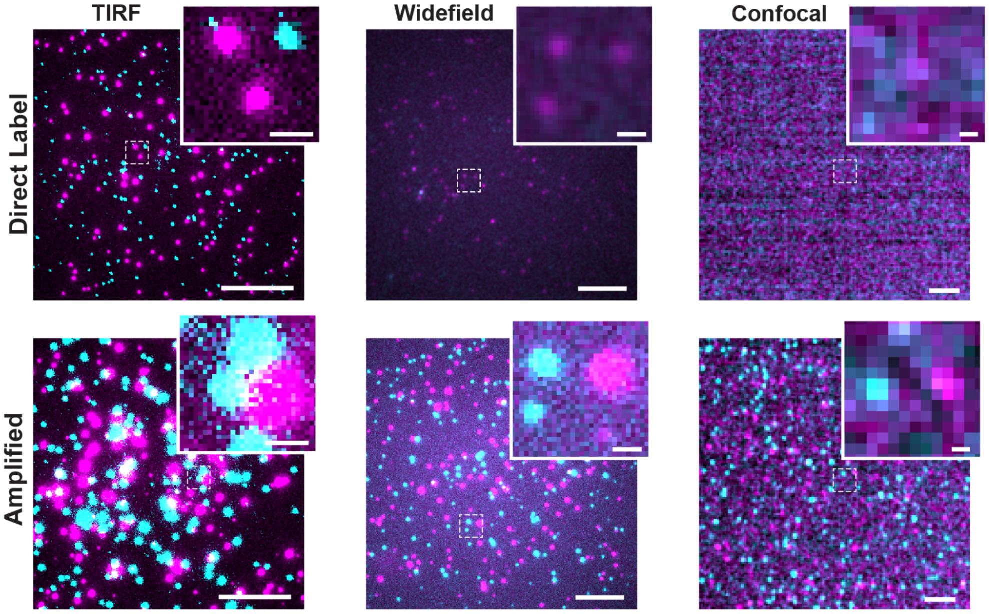


***SI Figure 3. Contrast Enhanced Images of Figure 2.*** *Images shown in* ***Figure 2*** *with contrast enhanced to visualize dim puncta. Dim puncta could be seen in the direct label 647 channel on the widefield microscope.*

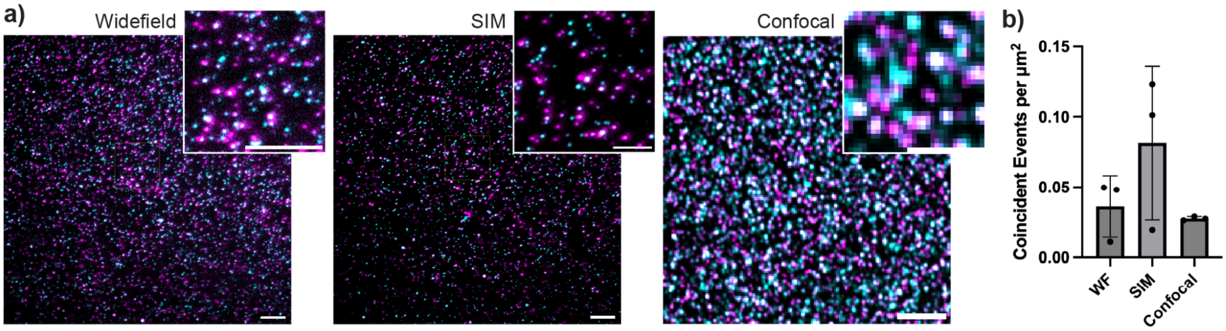


***SI Figure 4. Widefield vs. SIM (aSyn oligomers).*** *(a) Representative SAmPull images of aSyn oligomers immobilised in adjacent wells of a 96-well plate and imaged either by widefield, structured illumination, or spinning disk confocal microscopy. Scale bars are 20 µm for confocal*

*images, 10 µm for widefield images and SIM images. (b) Quantification of the mean coincident event density per well (n = 3 per imaging modality) for the data presented in (a).*

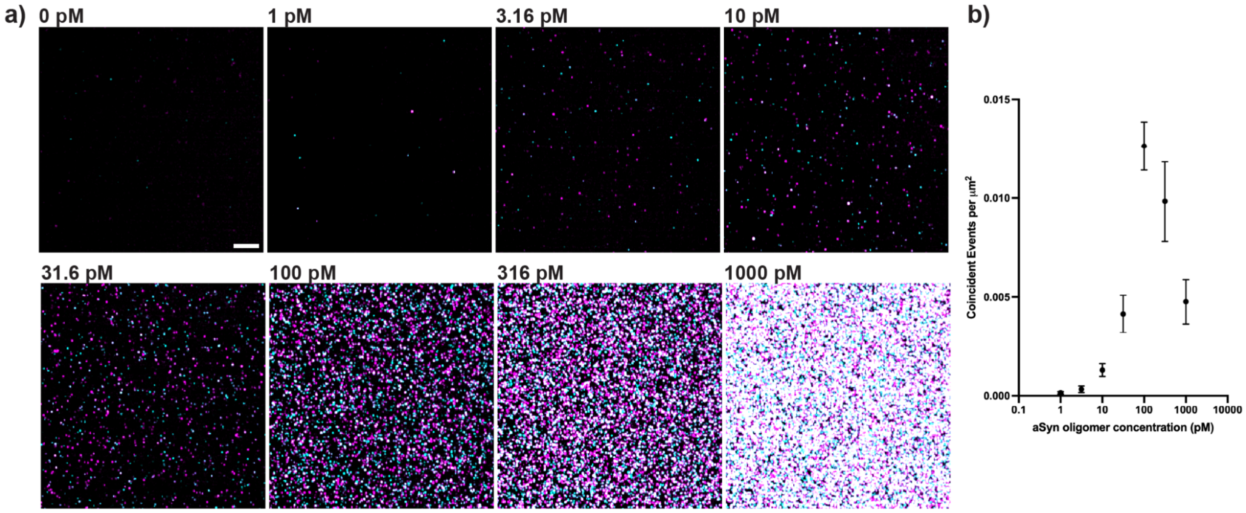



***SI Figure 5. Two-colour upper detection limit.*** *a) Representative SAmPull images of immobilised aSyn oligomers over a range of concentrations. Scale bars: 20 µm. b) Quantification of the density of aSyn oligomers detected by SAmPull from 1 pM to 1 nM of aSyn oligomers (n = 6 wells imaged across 121 FOVs).*
